# Extracellular vesicle-associated miR-28-5p is required for cell-extrinsic induction of chromosome mis-segregation in VHL-deficient renal cell carcinoma

**DOI:** 10.64898/2026.12.22.776165

**Authors:** Grace Richmond, Emily Golba, Alanna Sedgwick, Crislyn D’Souza-Schorey

## Abstract

Chromosomal instability (CIN) drives tumor evolution, metastasis, and therapeutic resistance, and has generally been viewed as cell-intrinsic, propagated vertically as cells divide. Recent evidence suggests that genomic instability can also propagate laterally via the physical transfer of damaged DNA, such as micronuclei or chromatin fragments, between cells. We elucidate a distinct, DNA-independent pathway in which extracellular vesicles deliver microRNAs that impair the cell division machinery. Large plasma membrane-derived microvesicles (MVs) shed by von Hippel-Lindau (VHL)-deficient clear cell renal cell carcinoma (ccRCC) cells increased the frequency of micronuclei in recipient cells. Induced micronuclei retained centromeric proteins and originated predominantly from lagging chromosomes and formed without detectable cGAS–STING activation. These ccRCC-derived MVs delivered miR-28-5p and reduced MAD2 levels in recipient cells, allowing mis-segregated chromosomes to persist into anaphase. Depletion of miR-28-5p from donor cells abolished both MAD2 repression and micronuclei induction, establishing a requirement for this cargo. Donor cell VHL status determined MV micronuclei inducing activity; MVs from VHL-restored cells were inactive, whereas MVs from cells expressing the tumorigenic exon-2-deleted variant pVHL172 induced micronuclei and further, altered partitioning of miR-28-5p between cells and MVs. ccRCC-MVs induced micronuclei in both VHL-restored tumor cells and endothelial cells. Thus, MVs constitute a transmissible cell-extrinsic component of chromosomal instability inducing mis-segregation in recipient cells through microRNA transfer.

## INTRODUCTION

Genomic instability is a key feature of nearly all tumors.[1] The major form of genomic instability is chromosomal instability (CIN), which refers to abnormal changes to chromosome number and structure. CIN, a recognized hallmark of cancer, has been strongly linked to tumor evolution as well as metastatic relapse and treatment resistance, both major causes of cancer mortality.[2] Chromosome abnormalities associated with CIN, such as micronuclei, are thought to disseminate through generations of cells during cell division,[3–5] although the cellular mechanisms of propagation and escalation of CIN that transforms localized lesions into lethal, aggressive malignancies are not fully understood. CIN is a prognostic factor for many tumors including clear cell renal cell carcinoma (ccRCC), where it is associated with increased metastasis and worse clinical outcomes.[6–8] The loss of the functional von Hippel Lindau (VHL) tumor suppressor gene, the primary inciting factor in ccRCC, is responsible for its characteristic CIN phenotype.[9] *VHL* loss has been shown to fundamentally disrupt mitotic fidelity, providing a basis for tumor evolution and aggressive disease. The genomic profile of ccRCC is defined by a low mutational burden but an exceptionally high degree of chromosomal instability.[10] The VHL variant, pVHL172, generated by alternative splicing and exon 2 skipping, lacks tumor suppressor function although cells exhibit extremely high levels of chromosomal instability and a highly tumorigenic sarcomatid phenotype.[11, 12]

Until recently, the propagation of CIN was characterized as a vertical phenomenon, wherein mis-segregated chromosomes sequestered within micronuclei are inherited by a single daughter cell and continue to mis-segregate during subsequent divisions.[2, 3] It is now thought that genome instability can also move laterally. Micronuclei and chromosome fragments are transferred between cells via contact-dependent nanotubes carrying genomic DNA, and transferred DNA can be retained, expressed and confer heritable traits on the recipient.[13] Extracellular vesicles (EVs) from genetically unstable, oncogene-driven cells likewise induce micronuclei in endothelial cells, an effect attributed to their DNA and chromatin cargo[14]. The commonality among these pathways is the physical relocation of instability, wherein the recipient cell acquires damaged DNA from another cell. However, it remains unknown whether cells can transmit CIN via a non-DNA cellular signal.

In the tumor microenvironment (TME), EVs facilitate intercellular communication through the horizontal transfer of protein and nucleic acid cargo to recipient cells, driving disease progression.[15, 16] Extracellular vesicles of varying sizes have been identified.[17–19] The latest MISEV guidelines classify EVs based on size. [20] ‘Small EVs’ have a diameter less than or equal to 200 nm, while ‘large EVs’ have a diameter greater than 200 nm. Small EVs include exosomes from late endosomal MVBs and small ectosomes/microvesicles ranging from 30 to 150nm that bud from the plasma membrane (PM). [21] Large EVs include PM-derived microvesicles (200 nm to 1 µm) and oncosomes (>1 µm) shed from tumor cells. Additional types of large EVs have also been described.[21] EVs released from cells in the TME may serve to modulate diverse cellular processes and through synchronized alterations, effectively transforming the local stroma into a supportive niche that shields the tumor from therapies and accelerates malignancy.[22] In ccRCC, EVs have been shown to confer pro-tumorigenic macrophage polarization, angiogenic potential and therapeutic resistance.[23–26]

In this study, we investigated the role of EVs in intercellular communication and CIN induction using VHL-deficient ccRCC cells as a model system. We show that EVs, and in particular, PM-derived large microvesicles (MVs) released from VHL-deficient ccRCC cells markedly enhance the frequency of micronuclei induction in recipient cells. MV-induced micronuclei originate mainly from lagging chromosomes. This induction of CIN requires MV-mediated transfer of miR-28-5p to recipient cells, which represses MAD2 (mitotic arrest-deficient 2) expression, a crucial spindle assembly checkpoint protein.[27] Further, we show that MVs from cells expressing a highly tumorigenic VHL variant, pVHL172 that lacks exon 2, also induce micronuclei in recipient cells, and that expression of this variant alters the partitioning of miR-28-5p between cells and MVs. ccRCC-MVs also induce CIN phenotypes in endothelial cells. These findings highlight a role for ccRCC-derived EVs in inducing genomic instability in recipient cells.

## RESULTS

### EVs induce CIN hallmarks in VHL-deficient ccRCC cells

CIN in ccRCC tumors correlates with high frequency of disease recurrence as measured by copy number alterations.[6] In this regard, our analysis of a relatively recent publicly available TCGA dataset of ccRCC tumors with clinical data from 532 patient samples, showed that high copy number variations (CNVs) were associated with lower overall survival (Figure S1A), and highlights the importance of understanding the cellular basis of CIN regulation in ccRCC. VHL deficiency in ccRCC cells leads to CIN hallmarks like abnormal nuclear morphologies and micronuclei formation.[9, 28, 29] These arise from mitotic errors, so their frequency is a reliable indicator of CIN and DNA damage. Since EVs play a role in intercellular communication in the TME, we investigated their potential to propagate CIN in ccRCC. We assessed the effects of EVs on micronuclei formation and nuclear abnormalities in the VHL-deficient ccRCC cell line, 786-O. Originally derived from a primary kidney tumor, 786-O is a widely used human model for studying ccRCC and is characterized by a loss of the *VHL* tumor suppressor gene.[28]

EVs released from 786-O cells were isolated and fractionated into small and large EVs and characterized as previously described.[26, 30] (Figure S1B-C). As expected, 786-O cells exhibited a baseline level of micronuclei. Incubation with EVs resulted in a 3-fold increase in the frequency of cells with micronuclei (Figure 1A,B). We also observed that the isolated L-EV fraction induced significantly greater effects compared to the small EV fraction on micronuclei induction. Hence, in this study we focused on assessing the roles of the L-EV population in CIN propagation. The L-EV fraction included vesicles from the culture supernatant that sedimented at 10,000g after centrifugation at 3,000g and therefore excluded the very large EVs like blebbisomes and oncosomes which are >1micron and pellet at 3,000g, and also small EVs that require 100,000g to sediment. This L-EV population, upon further fractionation in gradients as previously described,[26] ranged from >200nm to 1 micron in diameter by microflow cytometry (Figure S1B) and was enriched for classical large PM-derived MV markers like β-actin, Annexin A1, and ARF6[30, 31]and devoid of classical exosome cargos (Figure S1C). On this basis, the L-EV fraction will be referred to as large microvesicles (MVs) in this study. Analogous to 786-O cells, microvesicles released from RCC4 cells—another human ccRCC cell line harboring hemizygous VHL mutations that result in the loss of functional VHL—also induced micronuclei in recipient cells (Figure S1D). Notably, 786-O cells lack functional HIF1α and signal exclusively through HIF2α, whereas RCC4 cells express both isoforms, suggesting that MV-induced micronuclei formation is not contingent on the HIF1α-null status of 786-O.

**Figure 1.**
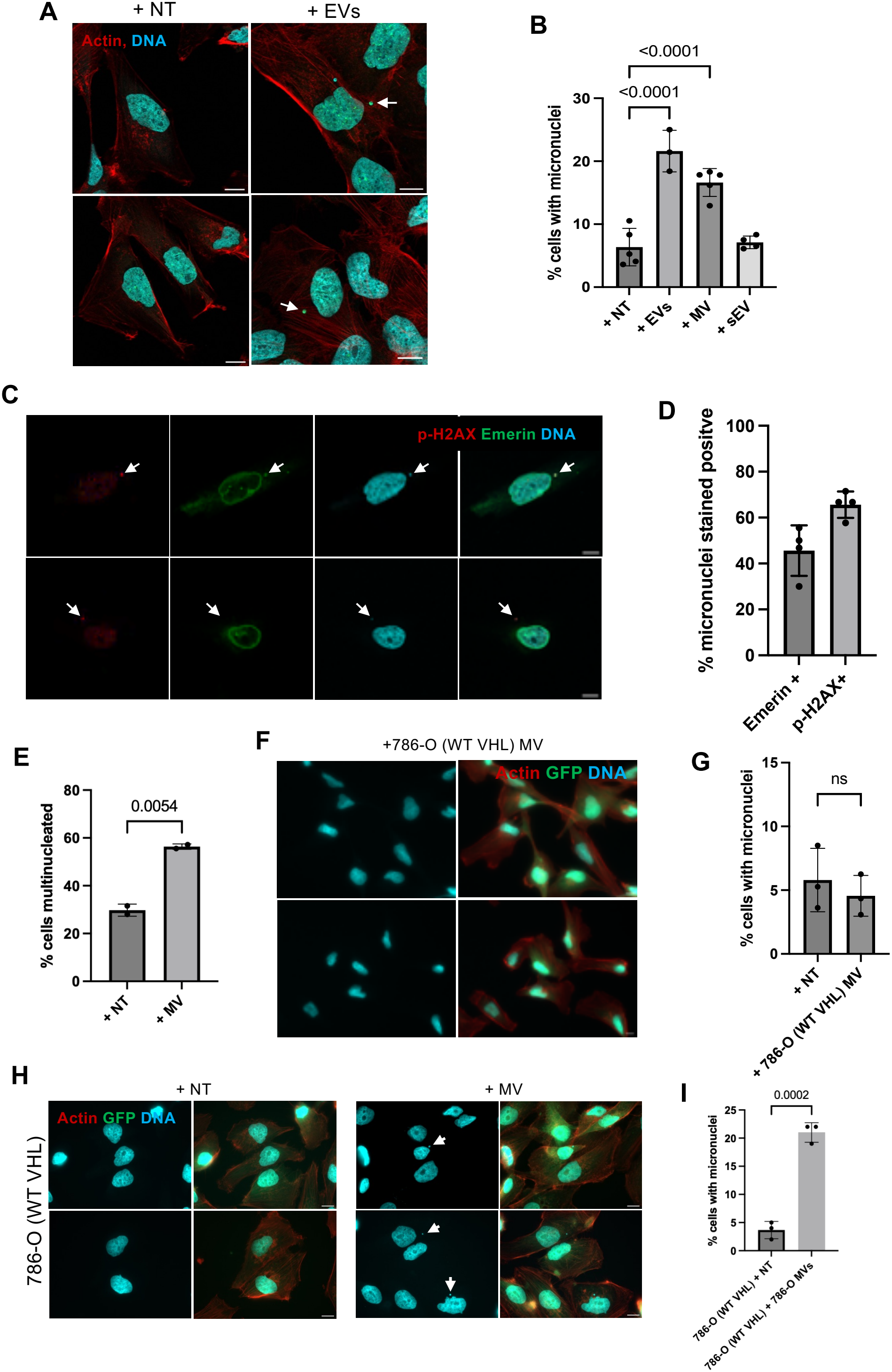
786-O MVs increase the frequency of micronuclei in recipient cells. **A, B)** 786-O derived EV, MV or sEV fractions from the growth media, or PBS alone (NT), were added to 786-O cells in culture for 48 hours and processed for confocal immunofluorescence microscopy. Labeling for actin and nuclei in EV treated cells (A). The percent of cells with micronuclei in each condition quantified from at least 10 fields per condition per replicate is shown. Data are presented as means ± standard deviation (SD). P-values were obtained by ordinary one-way ANOVA. **C)** MV-treated 786-O cells were stained for p-H2AX, Emerin, and nuclei. **D)** Percent of micronuclei that stained positive for Emerin and/or p-H2AX was quantified and plotted as means ± SD. The p-values were obtained by an unpaired t test. **E)** 786-O cells treated with vehicle control (NT) or MVs, were synchronized and the percent of cells that were mono- or multinucleated was quantified from at least 40 mitotic cells per condition and plotted as means ± SD from independent biological replicates. **F)** 786-O cells co-expressing GFP were treated with MVs released from 786-O (WT VHL) cells and stained for actin and nuclei. **G)** Micronuclei were manually quantified and plotted as means ± SD. n=3. The p-values were obtained by an unpaired t test. **H, I)** 786-O (WT VHL) cells were treated with MVs released from 786-O cells and stained for nuclei and actin. Scale bars, 20µM. The percent of cells containing micronuclei were quantified and plotted as means ± SD. n=3. The p-values were obtained by an unpaired two-tailed t test. Unless specified otherwise, Scale bars = 10µM and arrows indicate micronuclei.

To assess the integrity of micronuclei induced by MVs, cells were labeled for Emerin (nuclear envelope) and p-H2AX (damaged DNA). Less than half of the micronuclei showed Emerin labeling, while most showed p-H2AX labeling (Figure 1C-D). This suggests that most micronuclei contained damaged DNA but lacked an intact nuclear envelope. In genomically unstable cells, the cytosolic DNA sensor cGAS localizes to micronuclei and binds DNA, triggering the innate immune cGAS-STING pathway if exposed to the cytoplasm.[3, 5] We investigated cGAS localization to micronuclei. Antibody co-staining showed cGAS localized to less than 30% of micronuclei (Figure S2A). Further, phospho-STING levels remained unchanged, and we did not detect evidence of cGAS-STING pathway activation under these conditions. (Figure S2B). Additionally, there were no major morphological changes to nuclei such as alterations to nuclear area, circularity or roundness[29] after MV treatment (Figure S2C-E). Finally, when 786-O cells treated with MVs or mock treated were monitored for progression through mitosis, we observed an increase in the percent of multinucleated cells upon MV-treatment (Figure 1E). These studies show that MV transfer induces mitotic defects in recipient cells. The concomitant increase in multinucleated cells suggests that MV treatment could additionally compromise cytokinesis.

To determine if these ccRCC-MV-mediated effects were due to VHL loss, we tested MVs from 786-O cells expressing wild-type VHL (WT VHL) and GFP as a transfection reporter (Figure S2F-G). Unlike MVs from VHL-deficient tumor cells, those from WT VHL cells didn’t induce micronuclei formation, suggesting that CIN-inducing MV effects depend on VHL loss (Figure 1F-G). Given the high levels of intratumoral heterogeneity of VHL expression in ccRCC tumors,[32] we investigated the effects of 786-O MVs on recipient cells expressing WT VHL (Figure 1H-I). Remarkably, incubation with 786-O MVs increased micronuclei frequency in 786-O (WT VHL) cells, suggesting MVs induce chromosomal instability even with WT VHL. These results emphasize the role of MV-mediated intercellular communication in driving chromosomal instability.

### MV-induced micronuclei form from lagging chromosomes that persist into anaphase

Next, we investigated the formation of MV-induced micronuclei, specifically whether they originate from whole chromosomes or from acentric fragments. Because whole mis-segregated chromosomes retain their centromeres whereas fragments generated by DNA breaks do not, we assessed micronuclei for the presence of centromere proteins.[33] Labeling of MV-treated cells for centromere proteins CENP-A and CENP-B, showed that most micronuclei were labeled for CENP-A alone or in combination with CENP-B (Figure 2A-B). CENP-A, a histone H3 variant and nucleosome component, effectively marks functional centromere positions.[34]

**Figure 2.**
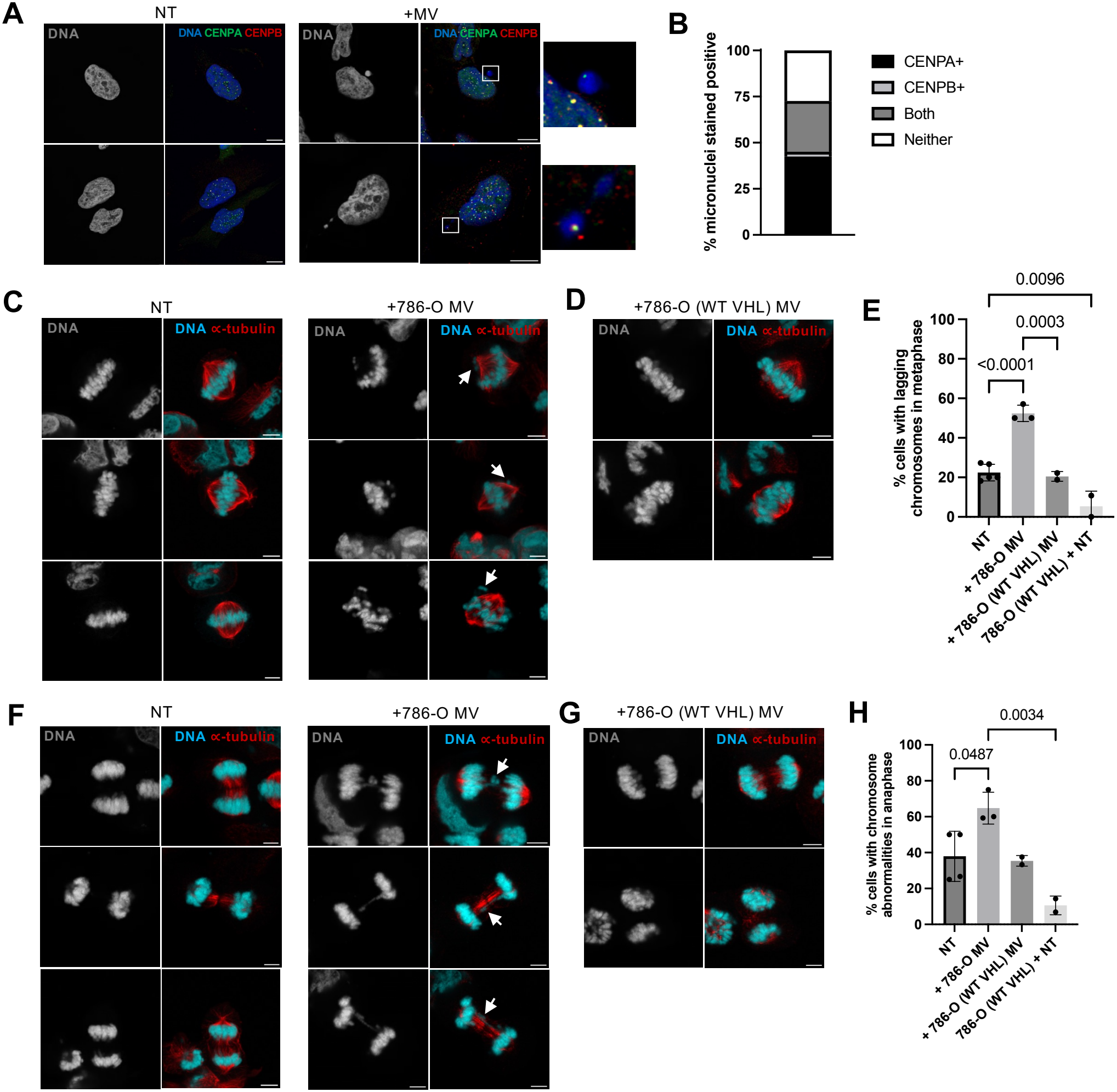
MV-induced micronuclei form from lagging chromosomes. **A)** 786-O cells treated with 786-O derived MVs or PBS vehicle control (NT) were stained for nuclei and CENPA/B. Scale bars, 10µM. **B)** The percent of micronuclei that stained positive for centromere proteins is shown. **C, D)** 786-O cells were treated with PBS (NT) or MVs derived from 786-O cells or 780-O (WT-VHL) cells and synchronized to metaphase. Cells were stained for stained using TO-PRO-3 iodide (DNA) and an antibody to ∝-tubulin. Arrows indicate lagging chromosomes. Scale bars, 5µM. **E)** The percent of cells with lagging chromosomes (mis-segregated to the spindle midzone, or mal-attached to the mitotic spindle) is shown. n=3. Data are presented as means ± SD. P-values were obtained by ordinary one-way ANOVA. **F, G)** 786-O cells were treated with PBS (NT) or MVs derived from 786-O cells or 780-O (WT-VHL) cells and synchronized to anaphase. Cells were fixed with methanol and stained using TO-PRO-3 iodide (DNA) and an antibody to ∝-tubulin. Arrows indicate lagging chromosomes and chromosome bridges. Scale bars, 5µM. **H)** The percent of cells with chromosomal abnormalities (lagging chromosomes or chromosome bridges) is shown. n=3. Data are presented as means ± SD. P-values were obtained by ordinary one-way ANOVA.

In contrast, CENP-B binds DNA sequences in centromeres to enhance centromere function by stabilizing CENP-A nucleosomes and kinetochore proteins.[35, 36] These findings suggested that the majority of MV-induced micronuclei contained intact centromeres and therefore likely originated from whole, mis-segregated chromosomes; the p-H2AX labeling noted above (Figure 1C-D) is consistent with damage acquired within micronuclei after their formation.

To determine at which stage of mitosis these errors arise, we examined synchronized cells at metaphase and at anaphase. In cells synchronized to metaphase, incubation with MVs increased the frequency of misaligned chromosomes — those excluded from the metaphase plate, positioned at the spindle midzone, or mal-attached to the mitotic spindle — relative to untreated cells (Figure 2C, 2E). Notably, incubation with 786-O MVs showed no additional changes to chromosome area, mitotic spindle angle, or diameter (Figure S3A-B), indicating that misalignment occurred without gross alteration of spindle geometry. In cells synchronized to anaphase, incubation with MVs increased the frequency of chromosomal abnormalities, including lagging chromosomes and chromatin bridges, relative to control cells (Figure 2F, 2H). Taken together, these observations delineate a sequence in which chromosomes failing to align at metaphase do not remain arrested but instead progress into anaphase as lagging chromosomes. This behavior, which is predicted by a compromised spindle assembly checkpoint, aligns with the reduction in MAD2 levels detailed below.

MVs derived from 786-O (WT VHL) cells did not significantly increase either misaligned chromosomes at metaphase (Figure 2D-E) or chromosomal abnormalities at anaphase (Figure 2G-H), indicating that this activity depends on donor VHL status. We did, however, note a small decrease in the average mitotic spindle angle in recipient cells treated with 786-O (WT VHL) MVs (Figure S3B). Given that VHL functions to stabilize the mitotic spindle,[9] we asked whether WT VHL could itself be transferred to recipient cells via MVs. Western blotting of MVs from 786-O (WT VHL) cells confirmed VHL as a cargo (Figure S3C) raising the possibility that WT-VHL from MVs contributes to enhanced spindle stability. We also did not detect MV-mediated changes in Aurora kinase phosphorylation (AURKA and AURKB), which regulate chromosome movement during mitosis[37] (Figure S3D-E).

### 786-O MVs contain miR-28-5p as cargo that is required for MAD2 repression in recipient cells

To understand the mechanisms by which MVs propagate CIN, we investigated the molecular cargo in ccRCC-derived MVs. VHL indirectly enhances MAD2 function by downregulating its inhibitory miRNA, miR-28-5p.[38] We tested for miR-28-5p in 786-O cells and MVs. As expected, qRT-PCR showed elevated miR-28-5p levels in 786-O cells compared to cells expressing WT-VHL (Figure 3A). However, miR-28-5p in 786-O MVs was higher than in whole cell lysates and equivalent MVs from 786-O (WT VHL) cells, suggesting increased cellular miR-28-5p and its enrichment in MVs (Figure 3A). To test if miR-28-5p was functionally transferred via MVs, we assayed recipient 786-O cells for MAD2 expression. Lower MAD2 levels were observed after incubation with 786-O MVs, but not with 786-O (WT VHL) MVs (Figure 3B-C).

**Figure 3.**
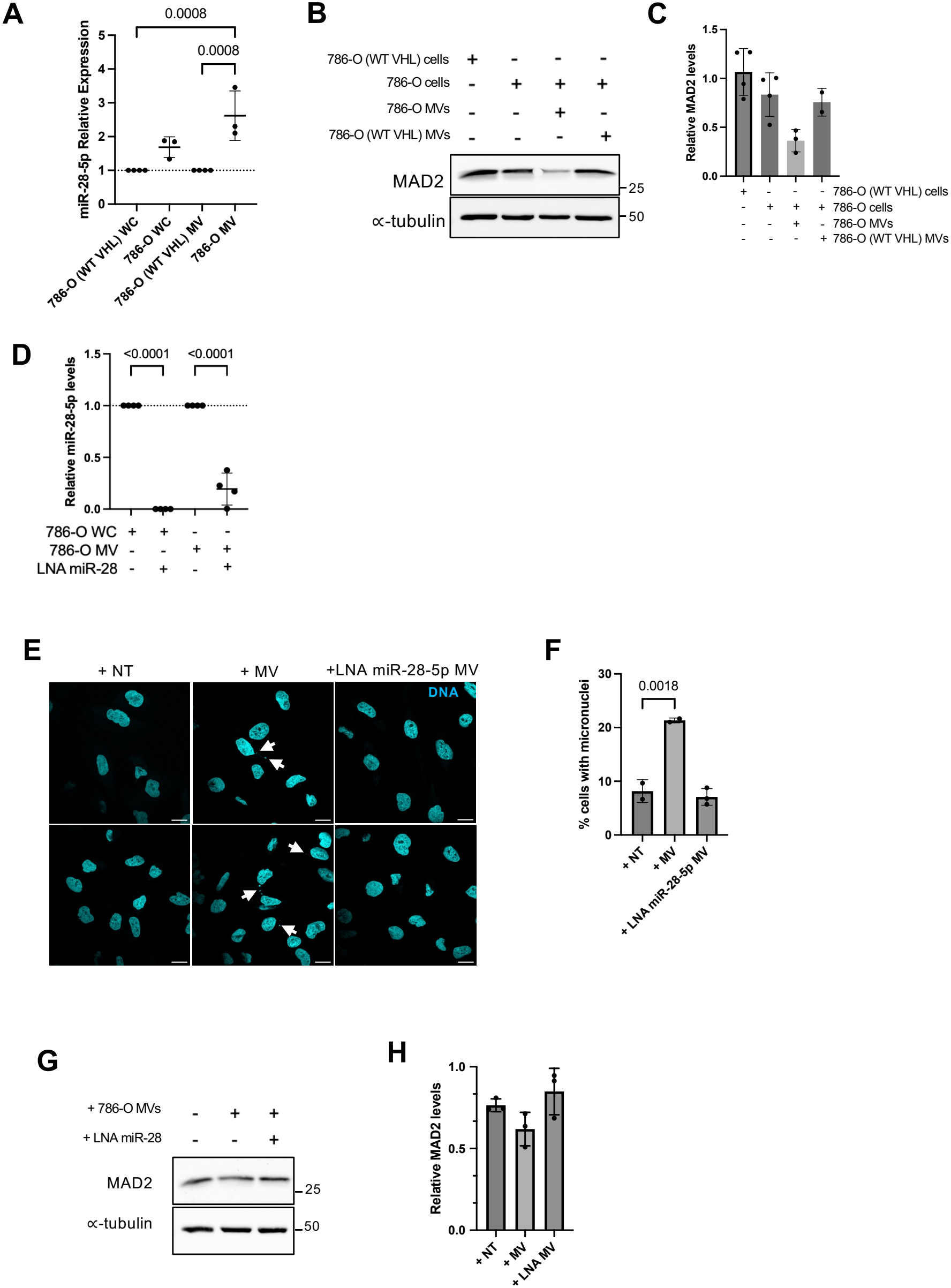
miR-28-5p is transported in 786-O MVs and induces micronuclei in recipient cells. **A)** qRT-PCR analysis of miR-28-5p in 786-O cells and MVs. Comparative analysis was performed against 786-O (WT VHL) cells or MVs to determine relative expression. Data are presented as means ± SD. n=3. **B, C)** Lysates of 786-O cells post treatment with PBS or MVs were separated by SDS-PAGE probed for MAD2 and ∝-tubulin expression by western blotting. Pixel densities were measured in Fiji and plotted as means ± SD. n=3. **D)** 786-O cells were transfected with an LNA inhibitor to miR-28-5p, and RNA harvested from both whole cells (WC) and corresponding MVs were utilized for miRNA qRT-PCR analysis of miR-28-5p. Comparative analysis was performed relative to an untreated control. **E, F)** MVs from LNA-treated 786-O cells were incubated with recipient 786-O cells. Cells were fixed and stained for nuclei. Arrows indicate micronuclei. Scale bars, 20µM. The percent of cells with micronuclei was quantified and plotted as means ± SD. n=3. The p-values were obtained by ordinary one-way ANOVA. **G, H)** MVs released from cells treated with the LNA inhibitor were incubated with 786-O cells for 48 hours. MVs were washed off and cell lysates were analyzed for MAD2 expression by western blotting. Pixel densities were quantified in Fiji.

To show that MV-induced micronuclei were at least partly due to miR-28-5p function, we examined cells and MVs expressing the locked nucleic acid inhibitor targeting miR-28-5p (LNA miR-28). Analysis of 786-O whole cells and MVs treated with LNA miR-28 showed decreased miR-28-5p levels (Figure 3D). When miR-28-5p-depleted MVs were incubated with recipient tumor cells, the frequency of micronuclei and MAD2 levels returned to baseline (Figure 3E-F, 3G-H). Taken together, these results suggest that miR-28-5p is a cargo in 786-O MVs that is transferred to tumor cells, increasing the frequency of micronuclei formation.

### Cells expressing the exon 2-deficient VHL variant show elevated basal CIN, and their MVs induce micronuclei via the same pathway as *VHL* null cells

We next assessed the effects of MVs from cells expressing the naturally occurring VHL mutant, pVHL172, which lacks exon 2. Exon 2 inactivation or deletion, often due to exonic/intronic mutations that trigger exon skipping, is associated with high tumorigenicity and worse prognosis relative to VHL-deficient tumors.[11, 39, 40] The exon 2-deficient (E2D) VHL mutant lacks the 55-amino acid region encoded by exon 2. When 786-O cells were transfected with a plasmid encoding E2D VHL and GFP (Figure S4A-B), the baseline levels of cells exhibiting micronuclei were significantly higher in the 786-O (E2D VHL) cells compared to their parental VHL-deficient counterparts (Figure 4A) suggesting that the E2D VHL-expressing cells had a higher incidence of CIN. Further, upon treatment with 786-O (E2D VHL) MVs, we observed a further increase in the frequency of cells with micronuclei above this elevated baseline (Figure 4B-C).

**Figure 4.**
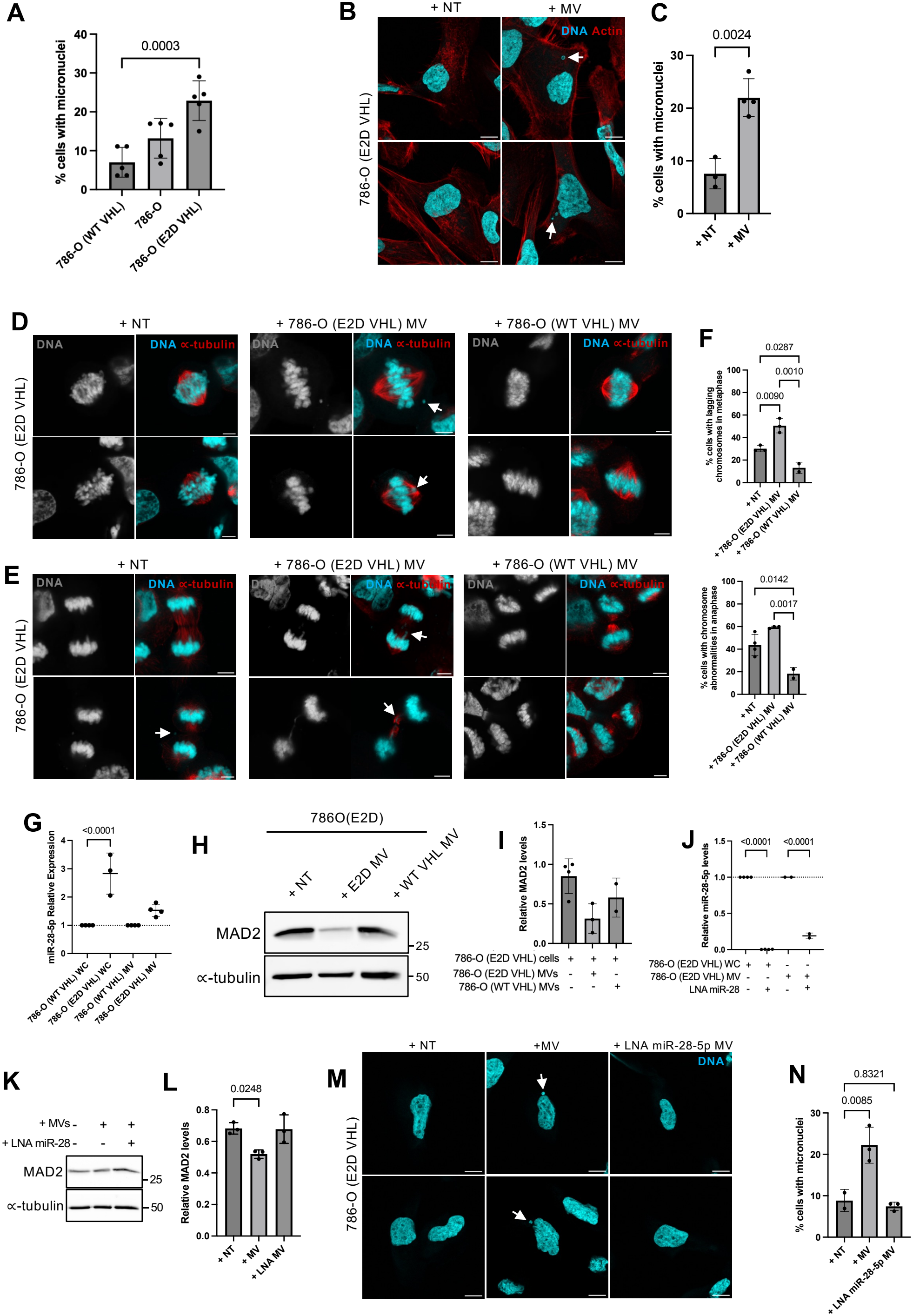
786-O cells expressing E2D VHL propagate micronuclei via miR-28-5p transfer. **A)** 786-O, 786-O (WT-VHL), 786-O E2D-VHL cell lines were fixed and stained for nuclei. The percent of cells with micronuclei was quantified and plotted as means ± SD. n=3. The p-value was obtained by an unpaired t test. **B,C)** 786-O (E2D VHL) cells treated with 786-O (E2D VHL) MVs were stained for nuclei and actin. Arrows indicate micronuclei. The percent of cells with micronuclei was quantified and plotted as means ± SD. n=3. The p-value was obtained by an unpaired t test. Scale bars, 10µM. **D, E)** 786-O (E2D VHL) cells were treated with PBS vehicle control or MVs derived from either 786-O (E2D VHL) or 786-O (WT VHL) cells and synchronized to either metaphase or anaphase as indicated. Cells were stained with TO-PRO-3 iodide (DNA) and ∝-tubulin. Arrows indicate lagging chromosomes. Scale bars, 5µM. **F)** The percent of cells with lagging chromosomes (metaphase) or chromosomal abnormalities (anaphase) was quantified and plotted as means ± SD. n=3. The p-values were obtained by ordinary one-way ANOVA. **G)** Total RNA was harvested from the cells and MVs followed by qRT-PCR for miR-28-5p. Comparative analysis was conducted using 786-O (WT VHL) cells or MVs to calculate relative expression. Data are presented as means ± SD. n=3. **H, I)** 786-O (E2D VHL) cells incubated with MVs as indicated were analyzed for MAD2 expression by western blotting. Pixel densities were measured in Fiji and plotted as means ± SD. **J)** qRT-PCR analysis of miR-28-5p in 786-O (E2D VHL) whole cells (WC) transfected with LNA to miR-28-5p and corresponding MVs. Comparative analysis was performed relative to an untreated control. **K, L)** MVs were collected from LNA-treated cells and incubated with 786-O cells. Cell lysates were probed for MAD2 by western blotting. Pixel densities were measured in Fiji and plotted as means ± SD. **M)** MVs from LNA-treated cells were incubated with recipient 786-O (E2D VHL) cells. Cells were stained with TO-PRO-3 iodide (DNA). Arrows indicate micronuclei. Scale bars, 10µM. **N)** The percent of cells with micronuclei was quantified and plotted as means ± SD. n=3. The p-values were obtained by ordinary one-way ANOVA.

Given the higher CIN frequency, we examined whether MV-induced genotoxicity in 786-O (E2D VHL) cells differed from that in VHL-deficient cells. Following synchronization of 786-O (E2D VHL) cells to metaphase, we observed an increase in cells with lagging chromosomes (Figure 4D, 4F) and chromosome abnormalities in anaphase (Figure 4E-F) upon MV incubation. Thus, like VHL loss, exon 2 deletion in VHL also facilitates MV-mediated micronuclei formation using similar cellular mechanisms.

We next examined MVs derived from 786-O (E2D VHL) cells for miR-28-5p. miR-28-5p was present as a cargo, and cellular levels in 786-O (E2D VHL) cells were higher than in VHL-deficient cells, which may contribute to their elevated basal frequency of micronuclei (Figure 4G). miR-28-5p was reduced in 786-O (E2D VHL) MVs relative to MVs from VHL-deficient cells, despite higher cellular levels in the E2D-expressing donors (Figure 4G). Because MV content fell while cellular abundance rose, this inverse relationship is not explained by substrate availability and instead implicates the exon 2-encoded region in the export of miR-28-5p to MVs. Despite this difference in distribution, 786-O (E2D VHL) MVs suppressed MAD2 levels in recipient cells, and this suppression was abolished when donor cells were treated with LNA miR-28 (Figure 4H-J, 4K-L). Inhibiting miR-28-5p in 786-O (E2D VHL) cells likewise abrogated the micronuclei phenotype and prevented MVs derived from these cells from inducing micronuclei in recipient cells (Figure 4L-N).

### 786-O MVs induce micronuclei formation in endothelial cells

ccRCC tumors are characterized by upregulation of hypoxia inducible factors (HIF1α and HIF2α) and increased angiogenesis, leading to highly vascularized tumors.[41] We therefore investigated whether 786-O MVs induced micronuclei formation in endothelial cells. Treatment with 786-O MVs increased the frequency of micronuclei in SVEC4-10 endothelial cells in a dose-dependent manner, while incubation with sEVs at matched particle number had no effect (Figure 5A-C, S5A). Treatment with VEGF did not induce micronuclei, indicating that the effect is not a general consequence of endothelial activation (Figure S5B). Co-staining with Emerin and p-H2AX (Ser139) revealed a higher proportion of Emerin-positive micronuclei in endothelial cells than in ccRCC cells, with comparable p-H2AX labeling (Figure 5D-G), suggesting that endothelial micronuclei more frequently retain an intact nuclear envelope. Endothelial micronuclei also stained positive for cGAS; however, p-STING levels did not change, and we did not detect evidence of pathway activation under these conditions (Figure S5C-D). Analysis of MAD2 levels in endothelial cells after incubation with 786-O MVs revealed a decrease relative to control cells (Figure 5H-I). These studies indicate that ccRCC MVs induce chromosome mis-segregation in non-tumor cell types through the same MAD2-dependent mechanism.

**Figure 5.**
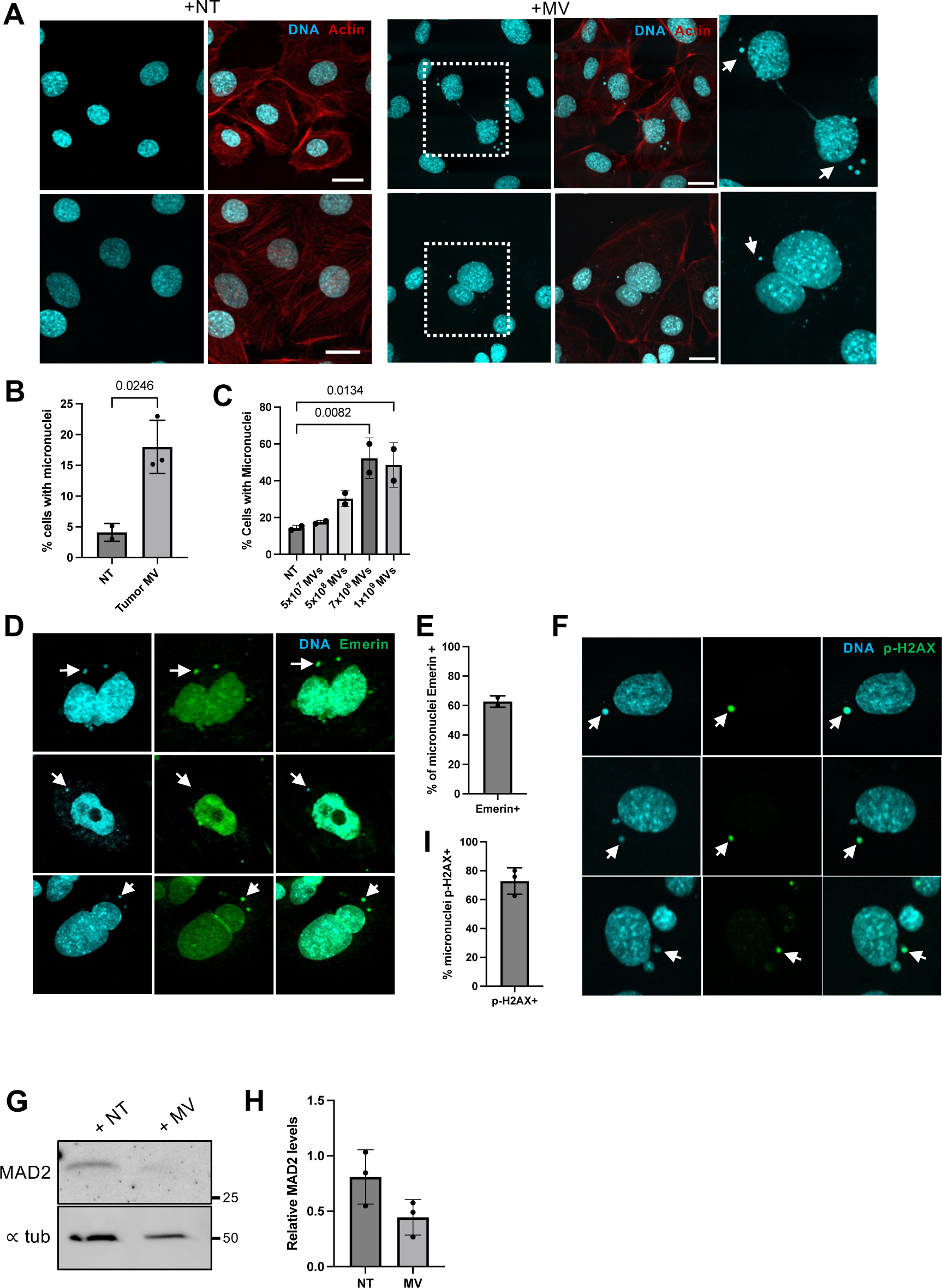
Tumor-MVs propagate micronuclei in endothelial cells. **A)** MV-treated SVEC4-10 endothelial cells were stained for actin and nuclei. Arrows indicate micronuclei. Scale bars, 20µM. **B)** The percent of cells with micronuclei was manually quantified and plotted as means ± SD. n=3. The p-value was obtained by an unpaired t test. **C)** Endothelial cells were treated with the indicated amount of MVs for a dose response and the percent of cells with micronuclei was plotted as means ± SD. **D-G)** MV-treated endothelial cells were fixed and stained with TO-PRO-3 iodide and labeled for Emerin or p-H2AX as indicated. Arrows indicate micronuclei. The percent of micronuclei that stained positive for each antibody was manually plotted as means ± SD. **H, I)** Whole cell lysates with and without MV treatment, were probed for MAD2 expression by western blotting. Pixel densities were measured in Fiji and plotted as means ± SD. n=3.

## DISCUSSION

Chromosomal instability has historically been characterized as a property inherent to a cell and its progeny. However, the findings presented herein, alongside recent reports of intercellular micronucleus and chromatin transfer, suggest that it also functions as a feature of a cell population, although the underlying mechanisms differ. Nanotube-mediated delivery was shown to relocate the instability itself wherein recipient cells internalize fragments of another genome, which may persist, undergo transcription, and alter the phenotype[14]. The mechanism described here does not involve transfer of chromosomal material. Instead, MVs released from ccRCC cells carry miR-28-5p, which is required for MAD2 repression and for the chromosome mis-segregation that follows in recipient cells. As such, the instability is not inherited from the donor but is generated de novo within the recipient cell. In principle, this mechanism enables a single unstable clone to destabilize a significantly larger population of neighboring cells without introducing foreign DNA detectable by the recipient’s immune sensors. This finding aligns with the observed absence of cGAS–STING activation in recipient cells.

We show that miR-28-5p is significantly higher in VHL-deficient ccRCC-MVs than in MVs released from ccRCC-cells expressing WT VHL. The depletion of miR-28-5p in donor cells eliminates both MAD2 repression and micronuclei induction in recipient cells, demonstrating that this cargo is essential for the observed effect. The resulting micronuclei arise from chromosomes that fail to align at metaphase and persist as lagging chromosomes into anaphase. MVs released from cells expressing the tumorigenic E2D VHL variant lacking exon 2 induce micronuclei through the same miR-28-5p-dependent mechanism, and these donors show altered partitioning of miR-28-5p between cells and vesicles.

The relationship between CIN and EV-based communication appears to run in both directions. CIN has recently been shown to increase EV secretion and to remodel EV cargo, with vesicles from CIN-high breast cancer cells promoting migration and invasion in recipient cells through transfer of extracellular matrix components.[42] Our findings indicate the opposite: EV cargo functions upstream of chromosomal instability by reducing a checkpoint protein. Taken together, these observations suggest a self-reinforcing circuit in which chromosome mis-segregation increases the output and alters the composition of EVs, and EVs in turn lower the threshold for mis-segregation in surrounding cells. The ccRCC setting is a particularly direct example, wherein loss of VHL destabilizes the mitotic spindle and generates CIN cell-intrinsically,[9] and the same lesion raises cellular miR-28-5p and promotes its recruitment into MVs, producing EVs that propagate the phenotype to neighbors. Whether such a circuit operates in tumors remains to be tested.

As observed in tumor cells, ccRCC-MVs also increased the frequency of micronuclei in recipient endothelial cells via MAD2 downregulation. These observations parallel the report that EVs from genetically unstable, oncogene-driven cancer cells induce micronuclei in endothelial recipients, an effect attributed to vesicular DNA and chromatin cargo.[13] Tumor MVs, including those characterized here, do carry genomic DNA.[30] However, depletion of a single miRNA from donor cells abolished both MAD2 repression and micronuclei induction in recipients, a result that unlikely if transferred DNA or chromatin were driving the phenotype. These findings suggest that EV-induced micronuclei in endothelial cells can arise by more than one route, and that the pathway described here operates through the recipient’s own division machinery rather than through acquired genomic material. Consistent with this interpretation, the micronuclei we observe retain centromere proteins, as expected of whole chromosomes mis-segregated by the recipient cell, rather than of fragments delivered from a donor.

An unexpected finding was the altered distribution of miR-28-5p between cytosol and MVs upon expression of E2D VHL. One possibility is that a substrate left undegraded by loss of the exon 2-encoded binding pocket [43] anchors miR-28-5p in the cytosol. Alternatively, E2D VHL expression may disrupt selective sorting, which for some miRNAs depends on hnRNPA2B1,[44],[45] a protein that VHL negatively regulates.[46] Investigating the relationship between VHL and RNA export will be an exciting area for future work.

In ccRCC, genomic instability is a prognostic factor for the success of therapies.[7, 8, 47] The finding that miR-28-5p, elevated in cells carrying VHL mutations, is required for MV-induced mis-segregation identifies a candidate target in advanced disease, and future work will examine how ccRCC therapies alter miR-28-5p content in shed vesicles. More broadly, these results define a route by which chromosomal instability is induced in cells and assign a pro-tumorigenic role to MVs within the tumor microenvironment.

## ACKNOWLEDGEMENTS

We thank Rose Nguyen, Alex Boomgarden and Sarah Gluck in the D’Souza-Schorey lab for their helpful contributions, Dr. Jeff Schorey for valuable insights and critical reading of the manuscript, and Sara Cole from the Notre Dame Integrated Imaging Facility for assistance with confocal microscopy and utilization of imaging software. This work was supported in part by NIH 1R03CA273598-01, NIH 1R01GM148708 and the Boler Foundation to CD-S.

## DATA AVAILABILITY

The data supporting the findings of this study are available within the article and its supplemental information. Requests for additional information may be directed to the corresponding author.

## Author contributions

G.R: Conceptualization, Investigation, Methodology, Formal analysis, Figures, Writing and Editing. E.G: Investigation, Methodology, Formal analysis, Figures, Editing. A.S: Investigation, Methodology C.D-S. Project administration, Conceptualization, Methodology, Formal analysis, Writing and Editing, Funding Acquisition.

## METHODS

### Cell Culture

786-O (RRID: CVCL_1051) and SVEC4-10 (RRID: CVCL_4393) cells were originally obtained from ATCC. 786-O cell lines were cultured in RPMI supplemented with 10% Atlas serum, 2 mM L-glutamine, 1mM sodium pyruvate, and 100 U/mL penicillin-streptomycin. SVEC4-10 cells were cultured in DMEM supplemented with 10% heat-inactivated Atlas serum, 2 mM L-glutamine, 1mM sodium pyruvate, and 100 U/mL penicillin-streptomycin. The RCC4 cells line was kindly provided by Dr. Xin Lu (University of Notre Dame) and maintained in DMEM, supplemented with 20% fetal bovine serum and 100 U/mL penicillin–streptomycin. All cell lines were routinely checked to ensure absence of mycoplasma contamination and maintained at 37°C in a humidified chamber containing 5% CO_2_.

### Antibodies

Antibodies to MAD2, p-STING (Ser366), p-H2AX( Ser139), CENPA/B, p-Aurora A (Thr288) and p-Aurora B (Thr232) were purchased from Invitrogen ThermoFisher; antibodies to α-tubulin, β-actin, Emerin and cGAS from Proteintech. VHL antibody was purchased from Cell Signaling. Secondary Alexa Fluor Plus antibodies for immunofluorescence and western blotting were purchased from ThermoFisher.

### Plasmids and transductions

pBabe-WT VHL-HA plasmid was purchased from Addgene (#19234, William Kaelin lab). EGFP-plasmids were cut from pBabe-WT VHL-HA and ligated to pEGFP-C1. E2D VHL was made by PCR amplification from 3’Rev of Exon 1 and 5’Fwd of Exon 3 of WT VHL. Frame deletion was confirmed by sequencing. WT and E2D VHL were subsequently subcloned from pBabe into the pUltra third generation lentiviral vector (courtesy of Dr. Malcom Moore via Addgene, #24129). 786-O cells expressing empty vector, WT VHL, and E2D VHL were produced following lentiviral transduction with pUltra virus particles, using polybrene to facilitate enhanced viral infection, and showed stable, 100% transduction after repeated passaging. For LNA inhibitor experiments, 786-O cells were transfected for 12 hours in a 6-well plate using lipofectamine RNAiMAX (ThermoFisher) and LNA miR-28-5p for a final concentration of 50nM, according to the manufacturer’s instructions. EV-depleted media was added and cells were allowed to shed MVs for 48 hours. Corresponding cells and EVs were harvested and used for downstream analysis.

### EV Isolations

Cells were expanded to reach ∼80% confluency at the time of media collection and allowed to shed EVs into media containing EV-depleted serum (Gibco, ThermoFisher) for 48-72 hours. Conditioned media was collected and EVs were isolated as previously described[26]. Briefly, media was subject to serial ultracentrifugation (300g, 3000g, 10,000g 100,000g) and isolated fractions were extensively washed with PBS and further purified using iodixanol density gradients. Isolated EVs were also resuspended in PBS and analyzed for particle concentration and size using a micro flow cytometer and size calibration relative to silica beads (Apogee Flow Systems). Calibration gates were determined using a mixture of silica beads at 180, 240, 300, 590, 880, and 1300 nm diameters. Data analysis was done using the Histogram Software (Apogee Flow Systems).

### Immunofluorescence microscopy

Cells were plated on glass coverslips and allowed to adhere for at least 5 hours. Cells were treated with MVs (∼10^9^) for 48 hours and fixed in 2% paraformaldehyde (Electron Microscopy Supply) or 100% methanol for slips stained with α-tubulin. Coverslips were washed with 1XPBS containing glycine and blocked and permeabilized in 5% BSA with 0.2% Triton-X-100 and 0.05% Tween 20. Coverslips were incubated with the indicated primary antibodies diluted in blocking buffer for 2 hours at RT. Cells were washed 3 x 5 minutes in IF wash buffer. Subsequently, fluorophore conjugated secondary antibodies were diluted in blocking buffer and incubated on the coverslips for 1 hour in the dark at RT. For actin and nucleic acid stains, cells were incubated with Alexa Fluor 555+ Phalloidin (1:200, ThermoFisher) or TO-PRO-3 iodide (1:50, Invitrogen), respectively. Cells were again washed 3 x 5 minutes in IF wash buffer and coverslips were mounted onto slides using anti-fade gold mounting media (Life Technologies). Prepared coverslips were imaged on either a Zeiss Axio Observer or a Leica Stellaris 8 DIVE confocal microscope using the 60X and 100X objectives.

### Cell Synchronization

For synchronization of cells prior to IF, cells were seeded in a vessel at ∼20% confluency ∼24 hours before treatment. Thymidine (Millipore Sigma) was added to the cells in fresh media at a final concentration of 2mM for 15 hours. Thymidine-containing media was removed and cells were incubated in fresh, complete media for 9 hours. A second thymidine block was performed and cells were incubated for 15 hours. Thymidine-containing media was again removed and replaced with fresh media containing 80 ng/mL nocodazole (Millipore Sigma) for 12 hours. Mitotic cells were collected using 0.5X Trypsin/EDTA and rinsed twice in complete media before use in downstream applications. Cells were either lysed for western blotting or fixed and stained on coverslips for immunofluorescence at the indicated stages of mitosis. Additionally, cells were transfected with plasmid containing H2B-mCherry using Lipofectamine 3000 (ThermoFisher) following the manufacturer’s instructions and treated with MVs overnight. Cells were plated on glass-bottom dishes (Grenier Bio-One) were synchronized as described above. Mitotic cells were imaged at 5-minute intervals for 8 hours using a Zeiss Axio Observer at 37°C and 5% CO2.

### Western Blotting

An equal number of cells were lysed into RIPA buffer containing 25mM Tris-HCl pH 7.6, 150mM NaCl, 1% sodium deoxycholate, 0.1% SDS, 1% Triton X-100, with the addition of 1X phosphatase inhibitor and mammalian protease inhibitor cocktails (Millipore Sigma). Insoluble fractions were removed by centrifugation at 15,000g for 20 minutes. Lysates were mixed with 4X SDS loading dye and boiled for 5 minutes. Protein separation was carried out by SDS-PAGE and transferred to an immobilon-FL PVDF membrane (Millipore Sigma). Membrane blocking was performed in either 5% nonfat milk or 5% bovine serum albumin (BSA; Millipore Sigma) in TBS for 1 hour at room temperature. Primary antibodies were incubated in 2% nonfat milk or BSA in TBS + 0.2% Tween-20 overnight at 4°C. Antibodies were diluted per manufacturer’s instructions. Membranes were washed in TBS + 0.1% Tween-20 for 4 x 5 minutes and incubated with Alexa Fluor Plus secondary antibodies diluted 1:10,000 in 2% nonfat milk or BSA in TBS + 0.2% Tween-20 for 1 hour at room temperature in the dark. Following antibody incubation, membranes were again washed 4 x 5 minutes in TBS + 0.1% Tween-20 and 2 x 5 minutes in TBS alone. A LiCor Odessey Scanner was used to image the blots, and densitometry was performed in Fiji.

### RNA Isolations and Quantitative PCR

Total RNA was isolated from 786-O cells or MVs using the *mir*Vana miRNA isolation kit (Invitrogen) per the manufacturer’s instructions. Briefly, an equal number of cells or the EV pellets were lysed in lysis/binding buffer with the addition of miRNA Homogenate Additive. Subsequently, the organic material was extracted using Acid-Phenol:Cholorform (Invitrogen) and total RNA was isolated and eluted into nuclease-free water. The total RNA was quantified using the QuantiFluor RNA system (Promega) and the fluorescence (492nm_Ex_/540nm_Em_) was measured using a GloMax plate reader. RNA concentrations were calculated relative to standard concentrations. An equal amount of RNA was used from whole cells or MVs to perform miRNA poly(A) tailing and reverse transcription using the TaqMan Advanced miRNA Assay (Applied Biosystems). Briefly, RNA was subject to a series of separate subsequent reactions of poly(A) tailing, adaptor ligation, reverse transcription, and miR-amplification. The resulting cDNA was used to perform qPCR using the TaqMan Advanced miRNA Assay has-miR-28-5p (Applied Biosystems). Comparative analysis was performed using WT VHL cells or MVs to calculate relative expression.

### TCGA dataset Analysis

The TCGA ccRCC dataset from the Genomic Data Commons (dbGaP Study Accession: phs000178; GDC project ID: TCGA-KIRC) was generated in August 2025. CNV burden and patient survival data was used to compute the optimal cutoff statistic in R Studio and group patients into high and low CNV burden. Resulting groups were compared and plotted in cBioPortal to generate the Kaplan Meier curve.

### Statistical Analysis and Image Quantitation

Relevant statistical details are presented in figure legends and was performed using GraphPad Prism 10 version 10.4.2. Student’s t-test was used to compare two groups with data that appeared to be normally distributed with similar variances. When comparing multiple treatment groups to a single control and the data were normally distributed, we performed one-way ANOVA with Dunnett’s correction for multiple comparisons. When multiple groups were being analyzed and each group was compared to all other groups and the data appeared normally distributed, we used one-way ANOVA with Tukey test to correct for multiple comparisons. Experiments were performed on at least 3 biological replicates under similar conditions. Nuclear size and shape analysis of immunofluorescence images was conducted using ImageJ version 2.16.0/1.54p. The percent of cells with micronuclei was manually counted and plotted using GraphPad Prism. In biological replicates, micronuclei were quantified by an investigator blinded to the treatment conditions. Analysis of synchronized cell chromosome area and mitotic spindle and diameter was conducted in ImageJ. Spindle angle measurements were carried out as previously reported.[48] For imaging experiments, representative images are shown with conclusions drawn from at least 10 fields of view across replicates.

## Supplemental Information

**Supplemental Figure 1.**
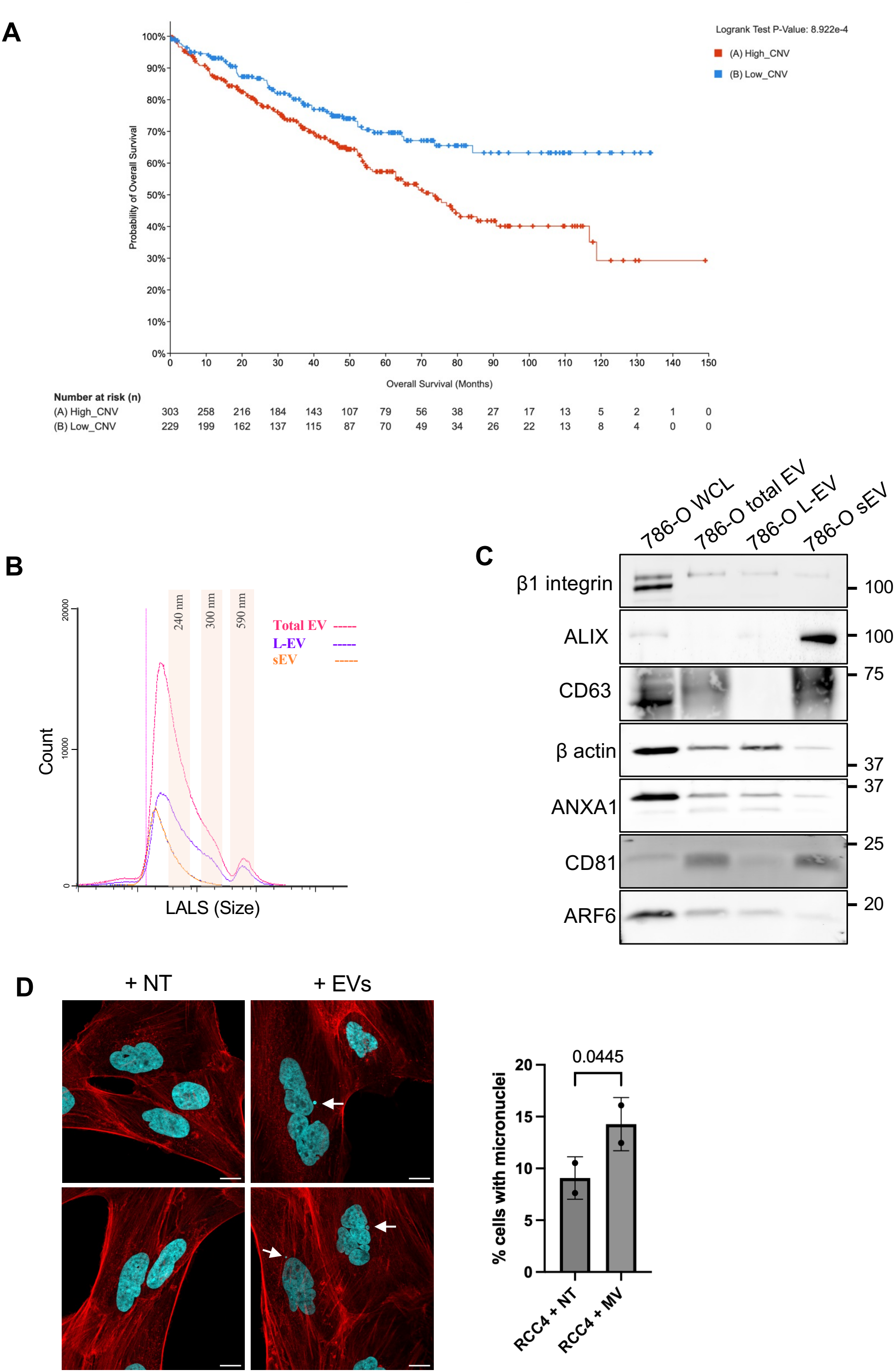
**A)** Kaplan Meier curve from high and low CNV patient groups constructed as described in the methods. The optimal cutoff point used to construct groups was 33 CNVs and the resulting groups contained 303 patients with high CNV burden and 229 patients with low CNV burden. **B)** Total EVs, L-EVs or sEVs were isolated from the conditioned media of 786-O cells as described and analyzed on a micro particle flow cytometer. Histogram plots were generated as large angle light scatter (LALS) vs particle count and representative plots are shown. **C)** Equal amounts of isolated EV fractions and whole cell lysates (WCL) as indicated were analyzed for the proteins indicated by western blotting. **D)** RCC4-derived MV fractions isolated from the growth media, or PBS alone (NT), were added to RCC4 cells in culture for 48 hours and processed for confocal immunofluorescence microscopy. Image (left) shows cell labeling for actin (red) and nuclei (blue). The percentage of micronuclei-positive cells in each condition was quantified across 20 fields of view per condition per biological replicate. Data are presented as means ± standard deviation (SD) from two independent biological replicates. P-values were obtained using a paired two-tailed Student’s t-test.

**Supplemental Figure 2.**
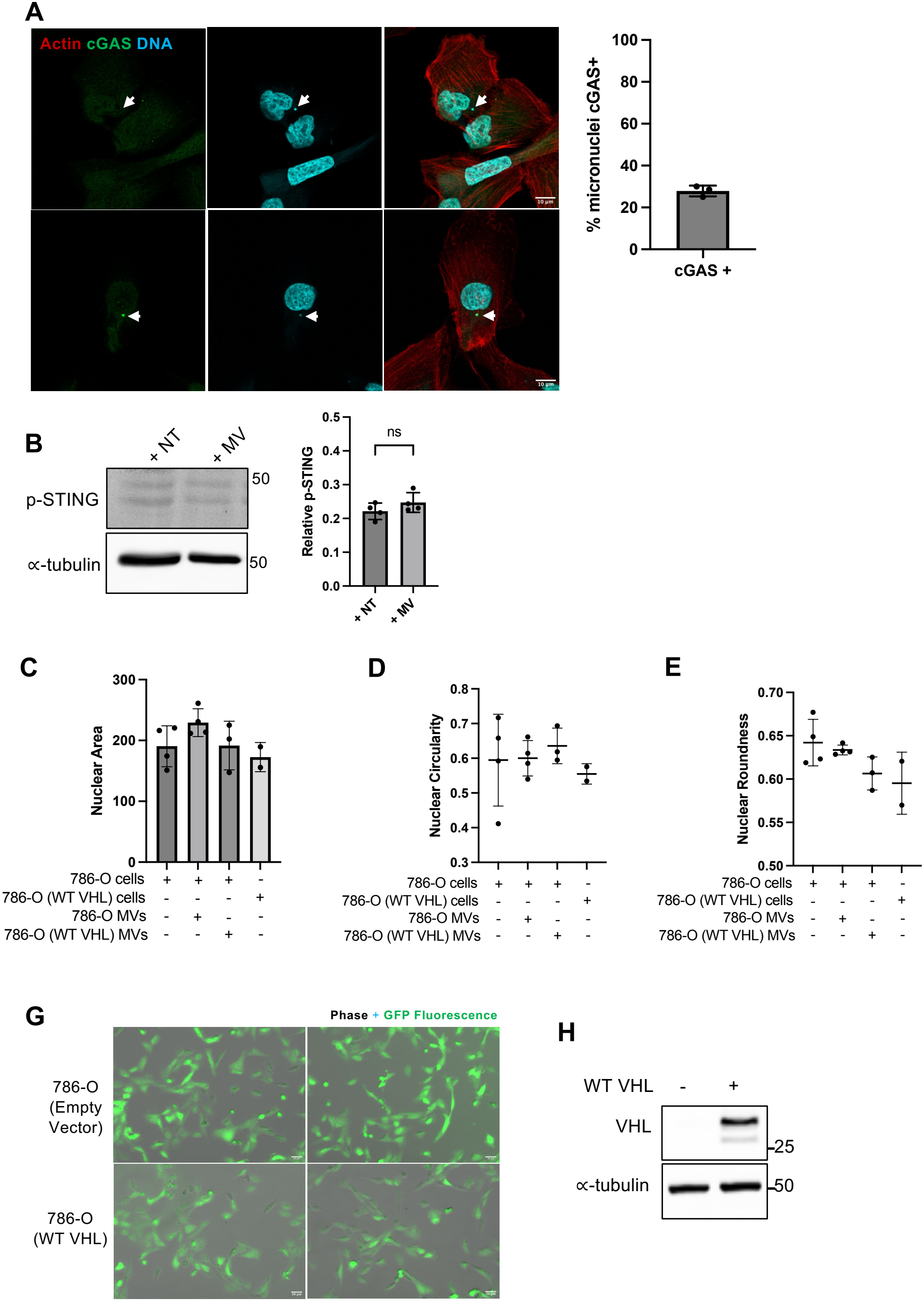
A) MV-treated 786-O cells were stained for actin (phallodin), DNA (TO-PRO-3 iodide), and cGAS. Arrows indicate micronuclei. Scale bars, 10µM. The percent of micronuclei that co-stained with cGAS was manually quantified and plotted as means ± SD from independent biological replicates. **B)** MV-treated 786-O cells were analyzed by western blotting for p-STING (Ser366) and α-tubulin. Pixel densities were analyzed in Fiji and plotted as means ± SD from independent biological replicates. The p-value was obtained by an unpaired two-tailed t test (ns= not significant). **C-E)** Nuclear area, circularity, and roundness were analyzed in Fiji. Data are plotted as means ± SD from independent biological replicates containing at least 9 fields of view per replicate. **F)** 786-O cells expressing GFP alone or wild type VHL (WT VHL) were imaged on phase using a Zeiss Axio Observer microscope. **G)** Equal amounts of whole cell lysate from 786-O and 786-O (WT VHL) cells were probed for VHL and ∝-tubulin by western blotting.

**Supplemental Figure 3.**
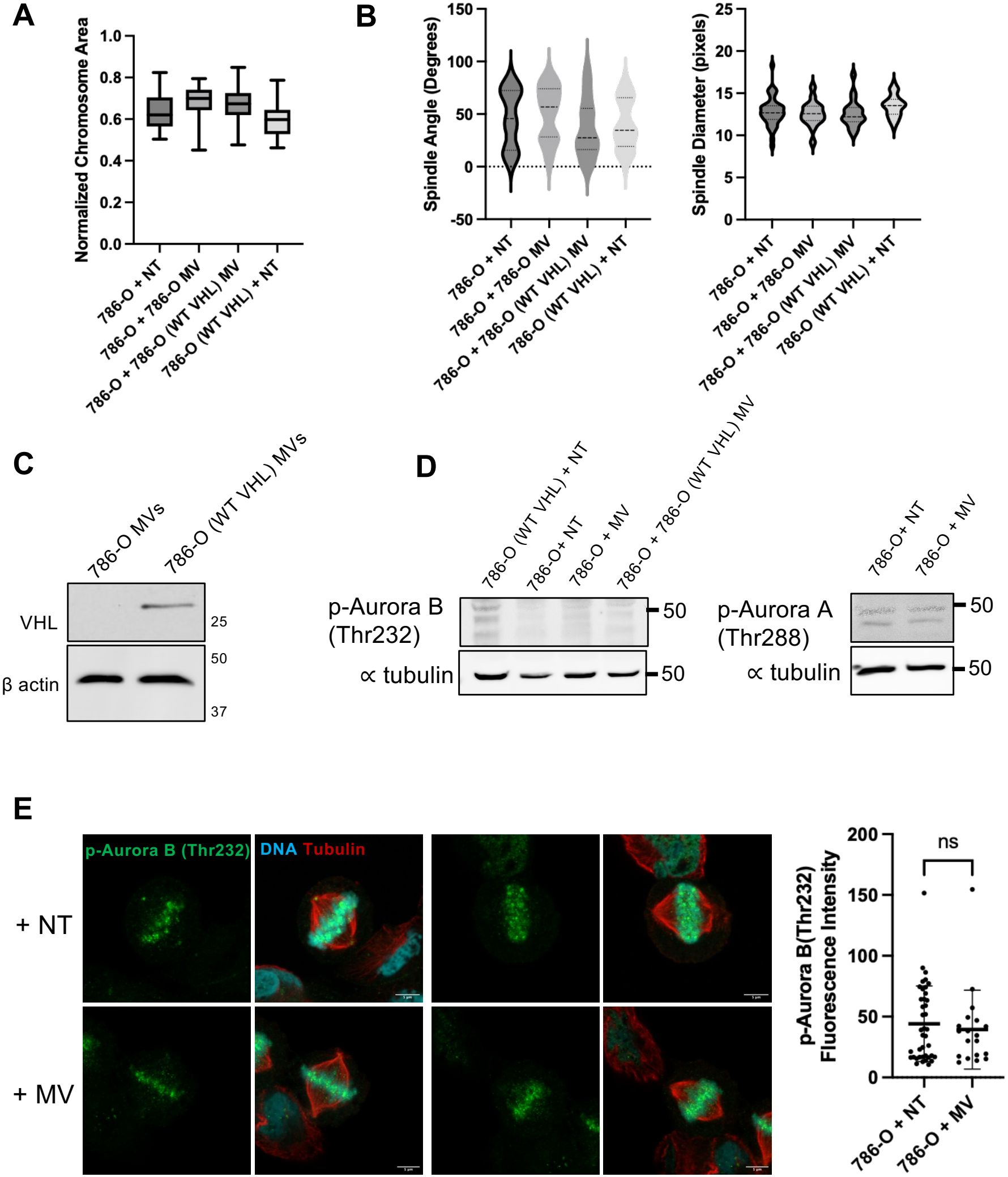
**A, B)** 786-O cells treated with vehicle control (NT) or MVs were synchronized to metaphase and chromosome area (A) and spindle angle and diameter (B) were measured in Fiji and plotted as means ± SD from independent biological replicates containing at least 6 fields of view per replicate. Chromosome area was normalized to the area of the whole cell. **C)** MVs derived from 786-O or 786-O (WT VHL) cells were analyzed for VHL and β actin by western blotting. **D)** 786-O cells mock treated (NT) or with MVs as indicated, were analyzed by western blotting for the proteins indicated. **E)** 786-O cells were treated with vehicle control (NT) or MVs, synchronized to metaphase, and stained for p-Aurora B (Thr232), DNA, and α-tubulin. Fluorescence intensity was quantified in Fiji and plotted as means ± SD from independent biological replicates.

**Supplemental Figure 4.**
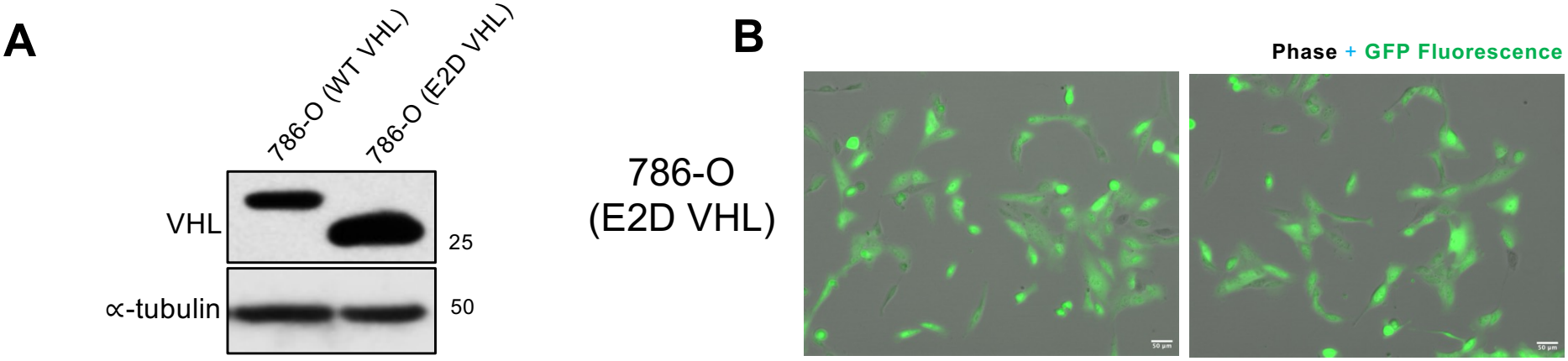
**A)** Lysates of 786-O cells expressing WT-VHL or VHL with exon 2 deletion (E2D VHL) were probed for VHL and α-tubulin by western blotting. **B)** 786-O cells expressing GFP alone or GFP and VHL-E2D were imaged using a Zeiss Axio Observer microscope.

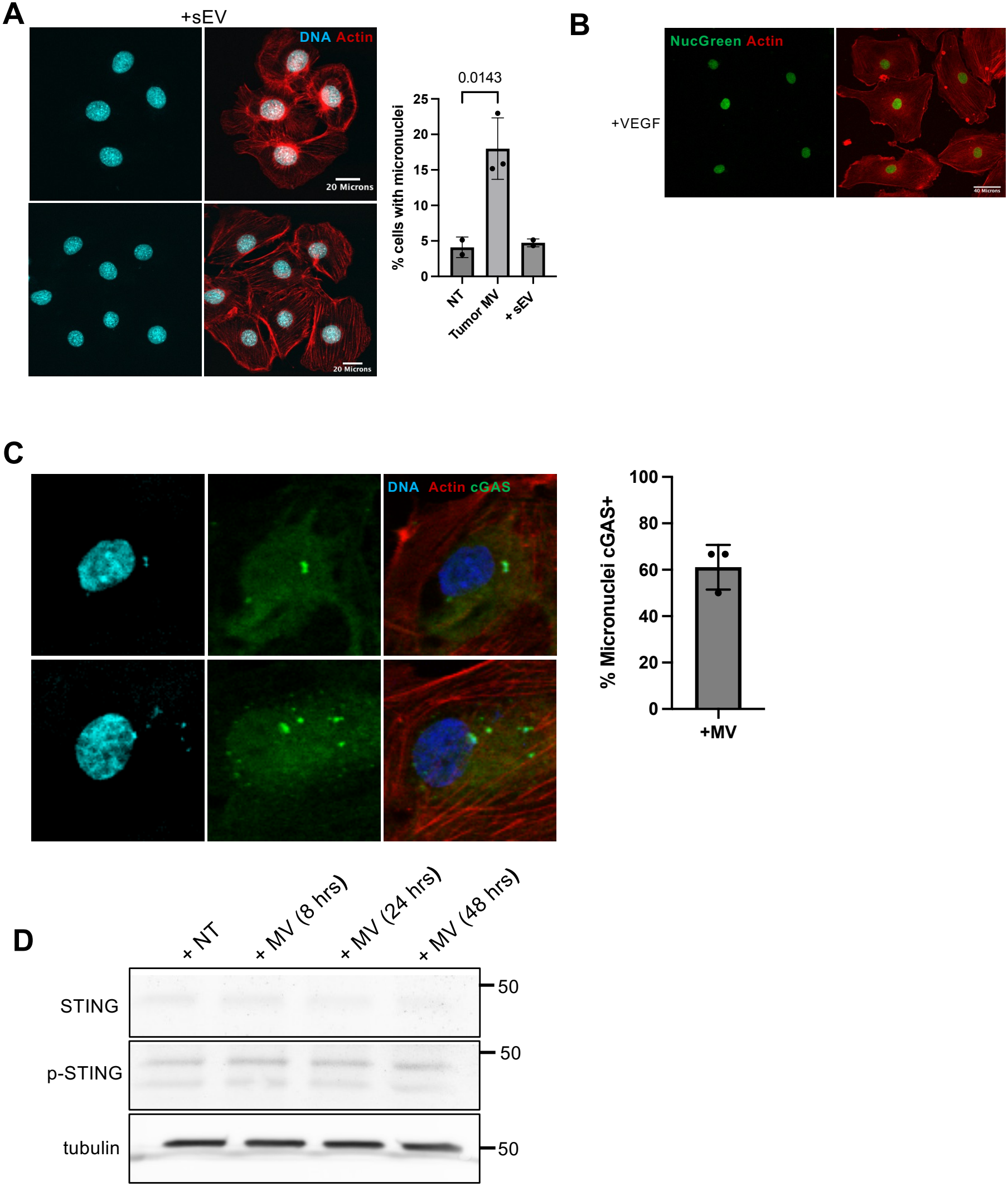

## REFERENCES

1. Negrini S, Gorgoulis VG, Halazonetis TD. Genomic instability an evolving hallmark of cancer. Nature Reviews Molecular Cell Biology2010. p. 220–8.

2. Hosea R, Hillary S, Naqvi S, Wu S, Kasim V. The two sides of chromosomal instability: drivers and brakes in cancer. Signal Transduct Target Ther. 2024;9(1):75. Epub 20240329. doi: 10.1038/s41392-024-01767-7. PubMed PMID: 38553459; PubMed Central PMCID: PMCPMC10980778.

3. Di Bona M, Bakhoum SF. Micronuclei and Cancer. Cancer Discov. 2024;14(2):214–26. doi: 10.1158/2159-8290.CD-23-1073. PubMed PMID: 38197599; PubMed Central PMCID: PMCPMC11265298.

4. He B, Gnawali N, Hinman AW, Mattingly AJ, Osimani A, Cimini D. Chromosomes missegregated into micronuclei contribute to chromosomal instability by missegregating at the next division. Oncotarget. 2019;10(28):2660–74. Epub 20190412. doi: 10.18632/oncotarget.26853. PubMed PMID: 31105868; PubMed Central PMCID: PMCPMC6505630.

5. Krupina K, Goginashvili A, Cleveland DW. Causes and consequences of micronuclei. Current Opinion in Cell Biology: Elsevier Ltd; 2021. p. 91–9.

6. Correa AF, Ruth KJ, Al-Saleem T, Pei J, Dulaimi E, Kister D, et al. Overall tumor genomic instability: an important predictor of recurrence-free survival in patients with localized clear cell renal cell carcinoma. Cancer Biology and Therapy. 2020;21(5):424–31. doi: 10.1080/15384047.2020.1721251.

7. Wei C, Tao T, Zhou J, Zhu X. Leveraging a Genomic Instability-Derived Signature to Predict the Prognosis and Therapy Sensitivity of Clear Cell Renal Cell Carcinoma. Clinical Genitourinary Cancer. 2024;22(2):134–48.e8. doi: 10.1016/j.clgc.2023.10.004.

8. Jonasch E, Walker CL, Rathmell WK. Clear cell renal cell carcinoma ontogeny and mechanisms of lethality. Nature Reviews Nephrology: Nature Research; 2021. p. 245–61.

9. Thoma CR, Toso A, Gutbrodt KL, Reggi SP, Frew IJ, Schraml P, et al. VHL loss causes spindle misorientation and chromosome instability. Nature Cell Biology. 2009;11(8):994–1001. doi: 10.1038/ncb1912.

10. Ma Q, Wang J, Qi J, Peng D, Guan B, Zhang J, et al. Increased chromosomal instability characterizes metastatic renal cell carcinoma. Transl Oncol. 2021;14(1):100929. Epub 20201103. doi: 10.1016/j.tranon.2020.100929. PubMed PMID: 33157517; PubMed Central PMCID: PMCPMC7649528.

11. Hascoet P, Chesnel F, Jouan F, Le Goff C, Couturier A, Darrigrand E, et al. The pVHL 172 isoform is not a tumor suppressor and up-regulates a subset of pro-tumorigenic genes including TGFB1 and MMP13. Oncotarget. 2017;8:75989–6002.

12. Chesnel F, Hascoet P, Gagné JP, Couturier A, Jouan F, Poirier GG, et al. The von Hippel-Lindau tumour suppressor gene: Uncovering the expression of the pVHL172 isoform. British Journal of Cancer. 2015;113(2):336–44. doi: 10.1038/bjc.2015.189.

13. Chennakrishnaiah S, Tsering T, Gregory C, Tawil N, Spinelli C, Montermini L, et al. Extracellular vesicles from genetically unstable, oncogene-driven cancer cells trigger micronuclei formation in endothelial cells. Sci Rep. 2020;10(1):8532. Epub 20200522. doi: 10.1038/s41598-020-65640-7. PubMed PMID: 32444772; PubMed Central PMCID: PMCPMC7244541.

14. Maurais EG, Mazzagatti A, Lin YF, Narozna M, Hu Q, Dahiya R, et al. Genome instability triggers intercellular DNA transfer between human cells. Cell. 2026. Epub 20260519. doi: 10.1016/j.cell.2026.04.041. PubMed PMID: 42161273; PubMed Central PMCID: PMCPMC13193222.

15. Clancy JW, D’Souza-Schorey C. Tumor-Derived Extracellular Vesicles: Multifunctional Entities in the Tumor Microenvironment. Annu Rev Pathol Mech Dis. 2023;18:205–29. doi: 10.1146/annurev-pathmechdis.

16. O’Brien K, Ughetto S, Mahjoum S, Nair AV, Breakefield XO. Uptake, functionality, and re-release of extracellular vesicle-encapsulated cargo. Cell Rep. 2022;39(2):110651. doi: 10.1016/j.celrep.2022.110651. PubMed PMID: 35417683; PubMed Central PMCID: PMCPMC9074118.

17. Clancy JW, Boomgarden AC, D’Souza-Schorey C. Profiling and promise of supermeres. Nat Cell Biol. 2021;23(12):1217–9. doi: 10.1038/s41556-021-00808-5. PubMed PMID: 34887514; PubMed Central PMCID: PMCPMC8656135.

18. Jeppesen DK, Zhang Q, Franklin JL, Coffey RJ. Extracellular vesicles and nanoparticles: emerging complexities. Trends Cell Biol. 2023;33(8):667–81. Epub 20230201. doi: 10.1016/j.tcb.2023.01.002. PubMed PMID: 36737375; PubMed Central PMCID: PMCPMC10363204.

19. Zijlstra A, Di Vizio D. Size matters in nanoscale communication. Nat Cell Biol. 2018;20(3):228–30. doi: 10.1038/s41556-018-0049-8. PubMed PMID: 29476154; PubMed Central PMCID: PMCPMC6652179.

20. Welsh JA, Goberdhan DCI, O’Driscoll L, Buzas EI, Blenkiron C, Bussolati B, et al. Minimal information for studies of extracellular vesicles (MISEV2023): From basic to advanced approaches. J Extracell Vesicles. 2024;13(2):e12404. doi: 10.1002/jev2.12404. PubMed PMID: 38326288; PubMed Central PMCID: PMCPMC10850029.

21. D’Souza-Schorey C, Di Vizio D. A class of large cell-like extracellular vesicles. Nat Cell Biol. 2025;27(3):372–4. doi: 10.1038/s41556-025-01611-2. PubMed PMID: 39984652; PubMed Central PMCID: PMCPMC12147561.

22. Lucotti S, Kenific CM, Zhang H, Lyden D. Extracellular vesicles and particles impact the systemic landscape of cancer. EMBO J. 2022;41(18):e109288. Epub 20220902. doi: 10.15252/embj.2021109288. PubMed PMID: 36052513; PubMed Central PMCID: PMCPMC9475536.

23. Pan Y, Lu X, Shu G, Cen J, Lu J, Zhou M, et al. Extracellular Vesicle-Mediated Transfer of LncRNA IGFL2-AS1 Confers Sunitinib Resistance in Renal Cell Carcinoma. Cancer Research. 2023;83(1):103–16. doi: 10.1158/0008-5472.CAN-21-3432.

24. Shen T, Miao S, Zhou Y, Yi X, Xue S, Du B, et al. Exosomal AP000439.2 from clear cell renal cell carcinoma induces M2 macrophage polarization to promote tumor progression through activation of STAT3. Cell Communication and Signaling. 2022;20(1). doi: 10.1186/s12964-022-00957-6.

25. Lim AR, Vincent BG, Weaver AM, Rathmell WK. Sunitinib and Axitinib increase secretion and glycolytic activity of small extracellular vesicles in renal cell carcinoma. Cancer Gene Therapy. 2022;29(6):683–96. doi: 10.1038/s41417-021-00345-1.

26. Richmond G, Nguyen R, Sedgwick A, Schorey JS, D’Souza-Schorey C. Large extracellular vesicles regulate endothelial angiogenic potential via paracrine and autocrine signaling. bioRxiv. 2025. Epub 20251219. doi: 10.64898/2025.12.17.694905. PubMed PMID: 41446091; PubMed Central PMCID: PMCPMC12724448.

27. De Antoni A, Pearson CG, Cimini D, Canman JC, Sala V, Nezi L, et al. The Mad1/Mad2 complex as a template for Mad2 activation in the spindle assembly checkpoint. Curr Biol. 2005;15(3):214–25. doi: 10.1016/j.cub.2005.01.038. PubMed PMID: 15694304.

28. Iliopoulos O, Kibel A, Gray S, Kaelin WG, Jr. Tumour suppression by the human von Hippel-Lindau gene product. Nat Med. 1995;1(8):822–6. Epub 1995/08/01. doi: 10.1038/nm0895-822. PubMed PMID: 7585187.

29. Gisselsson D, Bjö J, Hö M, Mertens F, Dal Cin P, Åkerman M, et al. Abnormal Nuclear Shape in Solid Tumors Reflects Mitotic Instability. Am J Pathol. 2001;158:199–206.

30. Clancy JW, Sheehan CS, Boomgarden AC, D’Souza-Schorey C. Recruitment of DNA to tumor-derived microvesicles. Cell Reports. 2022;38(9). doi: 10.1016/j.celrep.2022.110443.

31. Muralidharan-Chari V, Clancy J, Plou C, Romao M, Chavrier P, Raposo G, et al. ARF6-regulated shedding of tumor cell-derived plasma membrane microvesicles. Curr Biol. 2009;19(22):1875–85. Epub 20091105. doi: 10.1016/j.cub.2009.09.059. PubMed PMID: 19896381; PubMed Central PMCID: PMCPMC3150487.

32. Hu J, Tan P, Ishihara M, Bayley NA, Schokrpur S, Reynoso JG, et al. Tumor heterogeneity in VHL drives metastasis in clear cell renal cell carcinoma. Signal Transduction and Targeted Therapy. 2023;8(1). doi: 10.1038/s41392-023-01362-2.

33. Mateuca R, Lombaert N, Aka PV, Decordier I, Kirsch-Volders M. Chromosomal changes: induction, detection methods and applicability in human biomonitoring. Biochimie2006. p. 1515–31.

34. De Rop V, Padeganeh A, Maddox PS. CENP-A: The key player behind centromere identity, propagation, and kinetochore assembly. Chromosoma2012. p. 527–38.

35. Fachinetti D, Han JS, McMahon MA, Ly P, Abdullah A, Wong AJ, et al. DNA Sequence-Specific Binding of CENP-B Enhances the Fidelity of Human Centromere Function. Developmental Cell. 2015;33(3):314–27. doi: 10.1016/j.devcel.2015.03.020.

36. McKinley KL, Cheeseman IM. The molecular basis for centromere identity and function. Nature Reviews Molecular Cell Biology: Nature Publishing Group; 2016. p. 16–29.

37. Ali A, Stukenberg PT. Aurora kinases: Generators of spatial control during mitosis. Frontiers in Cell and Developmental Biology: Frontiers Media S.A.; 2023.

38. Hell MP, Thoma CR, Fankhauser N, Christinat Y, Weber TC, Krek W. Mir-28-5p promotes chromosomal instability in vhl-Associated cancers by inhibiting mad2 translation. Cancer Research. 2014;74(9):2432–43. doi: 10.1158/0008-5472.CAN-13-2041.

39. Lenglet M, Robriquet F, Schwarz K, Camps C, Couturier A, Hoogewijs D, et al. Identification of a new VHL exon and complex splicing alterations in familial erythrocytosis or von Hippel-Lindau disease. Blood. 2018;132(5):469–83. Epub 20180611. doi: 10.1182/blood-2018-03-838235. PubMed PMID: 29891534.

40. Chesnel F, Hascoet P, Gagne JP, Couturier A, Jouan F, Poirier GG, et al. The von Hippel-Lindau tumour suppressor gene: uncovering the expression of the pVHL172 isoform. Br J Cancer. 2015;113(2):336–44. Epub 20150602. doi: 10.1038/bjc.2015.189. PubMed PMID: 26035699; PubMed Central PMCID: PMCPMC4506380.

41. Krieg M, Haas R, Brauch H, Acker T, Flamme I, Plate KH. Up-regulation of hypoxia-inducible factors HIF-1a and HIF-2a under normoxic conditions in renal carcinoma cells by von Hippel-Lindau tumor suppressor gene loss of function. Oncogene. 2000;19:5435–43.

42. Zheng S, Tian R, Siburian M, Haider Rubio A, Liu Y, Wardenaar R, et al. Chromosomal instability promotes cell migration and invasion via EFEMP1 secretion into extracellular vesicles. EMBO J. 2026;45(10):3471–99. Epub 20260413. doi: 10.1038/s44318-026-00766-4. PubMed PMID: 41974939; PubMed Central PMCID: PMCPMC13187162.

43. Bonicalzi ME, Groulx I, de Paulsen N, Lee S. Role of exon 2-encoded beta -domain of the von Hippel-Lindau tumor suppressor protein. J Biol Chem. 2001;276(2):1407–16. doi: 10.1074/jbc.M008295200. PubMed PMID: 11024059.

44. Lee H, Li C, Zhang Y, Zhang D, Otterbein LE, Jin Y. Caveolin-1 selectively regulates microRNA sorting into microvesicles after noxious stimuli. J Exp Med. 2019;216(9):2202–20. Epub 20190624. doi: 10.1084/jem.20182313. PubMed PMID: 31235510; PubMed Central PMCID: PMCPMC6719430.

45. Clancy JW, Zhang Y, Sheehan C, D’Souza-Schorey C. An ARF6-Exportin-5 axis delivers pre-miRNA cargo to tumour microvesicles. Nat Cell Biol. 2019;21(7):856–66. Epub 20190624. doi: 10.1038/s41556-019-0345-y. PubMed PMID: 31235936; PubMed Central PMCID: PMCPMC6697424.

46. Liu Y, Zhang H, Li X, Zhang C, Huang H. Identification of anti-tumoral feedback loop between VHLalpha and hnRNPA2B1 in renal cancer. Cell Death Dis. 2020;11(8):688. Epub 20200811. doi: 10.1038/s41419-020-02861-8. PubMed PMID: 32826868; PubMed Central PMCID: PMCPMC7443127.

47. Clark DJ, Dhanasekaran SM, Petralia F, Pan J, Song X, Hu Y, et al. Integrated Proteogenomic Characterization of Clear Cell Renal Cell Carcinoma. Cell. 2019;179(4):964–83.e31. doi: 10.1016/j.cell.2019.10.007.

48. Clancy JW, Sheehan CS, Tricarico CJ, D’Souza-Schorey C. Aberrant endocytosis leads to the loss of normal mitotic spindle orientation during epithelial glandular morphogenesis. Journal of Biological Chemistry. 2018;293(31):12095–104. doi: 10.1074/jbc.RA117.001640.

